# Drone-based monitoring reveals spatiotemporal niche partitioning between an endemic and an invasive reptile

**DOI:** 10.64898/2026.12.28.777155

**Authors:** Lou Clion, Grégory Deso, Iliana Maheo, Jérémie Souchet, Jean-Michel Probst, Xavier Porcel, Jean-Christophe de Massary, Nicolas Dubos

**Affiliations:** Association AHPAM, 384 Route Caderousse, 84100 Orange, France; Association Nature Océan Indien, 46 Rue des Mascarins, 97429 Petite-Île, La Réunion, France; Association Nature & Patrimoine des Mascareignes, 131 Chemin Carosse, Villèle, 97435 Saint-Gilles-les-Hauts, La Réunion, France; CIBIO, Research Centre in Biodiversity and Genetic Resources, InBIO, Universidade do Porto, Campus Agràrio de Vairão, Rua Padre Armando Quintas, No 7, 4485-661 Vairão, Portugal; PatriNat - Patrimoine naturel (Muséum national d’Histoire Naturelle - 36 rue Geoffroy-Saint-Hilaire - 75005 Paris - France); Dubos Research, Astrolabe CAE, 8 Place du Colombier, 35000 Rennes

**Keywords:** Arboreal reptiles, Biological invasions, habitat use dynamics, niche displacement theory, Perch height, phenology, Reunion Island

## Abstract

Species dwelling in habitats that are inaccessible to observers (e.g. canopy, cliffs) suffer from a severe sampling bias when based on ground observation. In addition, making fine-scale ecological inferences on species habitat use or habitat use dynamics demands extensive fine-resolution data, which is costly. This is particularly problematic in the case of sympatry between native and invasive species. In response to an invasion, species may shift their ecological niche, either through space or time to mitigate the effect of the invasion. Measurements of habitat use and activity patterns could prove useful to understand mechanisms of coexistence and niche differentiation. However, ground-based observation may overlook some components of species niches, or omit critical time windows. Moreover, addressing microhabitat use and its dynamics requires substantial sampling efforts, and would be subject to sample bias for habitats with limited access. We developed a drone-based monitoring protocol focussing on two sympatric gecko species (the endemic *Phelsuma inexpectata* and the invasive *P. laticauda*, known to compete for resources). Based on a formerly optimized methodology, we examined 3087 drone images, taken every hour on *Pandanus* trees, with both vertical and horizontal angle of view. We tested for spatial-only, temporal-only and spatiotemporal partitioning of the niche between the two geckos using parametric tests and generalized additive mixed models and information theory. We found that *P. laticauda* used slightly higher perches than *P. inexpectata*, but with a high overlap, suggesting no spatial partitioning. Neither found we a temporal partitioning, since most individuals were active during the same periods. We found evidence of a niche partitioning only when accounting for both space and time, with an alternation of perch height during the day between the two species. We show that such a pattern would have been ignored when based on ground observation only. Such a spatiotemporal niche partitioning could explain the persistence of the native species despite the presence of its competitor. Drone-based monitoring should constitute a meaningful advance in our understanding of the mechanisms of invasion and coexistence, and more broadly in ecological inference.

## 1. INTRODUCTION

Incomplete knowledge of the ecological niche of a species is particularly problematic when studying the impact of invasive alien species (IAS). Upon introduction to new environments, IAS are released from the biotic pressure that keeps their distribution at equilibrium in their native range. As a result, their realized ecological niche extends (Dubos et al., 2025), which brings more opportunity to establish in regions occupied by local species with similar habitat use. Native species are often impacted by invasive ones through ecological niche overlap, that is the proportion of ecological niche shared by two species. The overlap can be trophic (i.e. shared diet; Chesson, 2000; Schoener, 1974; (Deso et al., 2026), spatial (i.e. shared structural habitat; (Augros et al., 2018; Renet et al., 2024) or temporal (i.e. shared periods of activity; (Dubos et al., 2020). Niche partitioning between an IAS and a native species can be spatiotemporal, but this has rarely been documented to date (but see a case study in insects: Blubaugh et al., 2022;; in mammals: Louhichi et al., 2024). Ecological niche overlap can drive the decline of a native species when the invasive one is more competitive (Deso et al., 2023). In some cases, native species can persist in sympatry with their alien counterparts through mechanisms of microspecialization leading to niche shift and partitioning (Angetter et al., 2011; Tingley et al., 2014). However, ground-based sampling in dense or vertical habitats creates massive observer bias, which prevents from monitoring micro-habitat use, habitat use dynamics, or putative niche shifts caused by invasive species. A proper quantification of ecological niche overlap or partitioning implies a comprehensive understanding of spatial and temporal patterns of species habitat use (and testing for spatiotemporal niche partitioning) at high resolutions.

Field sampling at high temporal and spatial resolution is costly and time-demanding. In addition to the issue of field accessibility, unveiling fine-scale patterns of habitat use requires the development of new field sampling methodologies. Some species dwell in habitats that are hardly accessible to field operators (e.g., cliffs, canopy), and ground-based field sampling strategies such as visual counts along transects or opportunistic observations may fail to detect individuals (Dubos et al., 2023b). Therefore, some parts of the ecological niche may be omitted or downplayed, and researchers may overlook important components of species habitat use (Monks et al., 2022). Drone imagery is a promising and represents an increasingly affordable avenue for biodiversity monitoring (Aota et al., 2021; Dubos et al., 2023b; Landeo-Yauri et al., 2020; Schad and Fischer, 2022; Varela-Jaramillo et al., 2023). Drone-based monitoring enables to sample inaccessible components of a habitat. With the equipped gyroscope, high-precision geolocation devices and flight path functionalities, drones may help monitoring species on a more comprehensive proportion of their ecological niche with a high cost-effectiveness. More broadly, drone-based monitoring enables correction for observer bias in vertical habitat monitoring and provides more comprehensive empirical data for ecological hypothesis testing.

Spatial and temporal habitat partitioning between invasive and endemic species is fairly documented for plants, invertebrates and mammals (Albrecht and Gotelli, 2001; Cordero et al., 2024; Cornuault et al., 2015; Wang et al., 2021; Zou, 2025), but remains under-studied in reptiles (but see Carrascal and Díaz, 2006; García-Rodríguez et al., 2023; Montaña, 2025). This gap is partly explained by the difficulty of reliably detecting arborical species in the canopy, making the simultaneous survey of two coexisting species particularly difficult with ground-based methods, such as opportunistic observation, visual transects survey, pitfall and funnel traps, under-plate survey, and systematic sampling (Bell, 2009; Lettink and Monks, 2016; McDiarmid et al., 2012). These methods present substantial limitations depending on the target species and habitats; low-density arborical species present specific challenges, as their detection by an observer on foot strongly depends on his/her visual acuity and field accessibility, and trapping methods are poorly suited for canopy-dwelling individuals (Lettink and Monks, 2016; McDiarmid et al., 2012). Those constraints limit the repeatability and standardization of protocols, making long-term monitoring of an already-rare and fragmented population difficult by invisibilising the canopy. For reptiles, this niche is mainly shaped by physiological requirements for thermoregulation and water balance needs (Croak et al., 2013; Irschick and Losos, 1999). Individuals select sites that offer surfaces with direct sun exposure as well as shaded refuges, allowing them to cool down during the hottest hours of the day, while also providing protection from predators and suitable sites for egg-laying (Bungard et al., 2014; Harmon et al., 2008). When competing species occupy the same niche, they tend to specialize and shift their niche in order to evade competition for resources, potentially leading to niche partitioning takes place (Scriven et al., 2016; Tingley et al., 2014). It reduces their niche overlap, thereby allowing their coexistence (Cordero et al., 2024; Hutchinson, 1957; Schoener, 1974). Just as ecological overlap, niche partitioning can occur along several independent or combined dimensions: space (differential use of horizontal or vertical space; Augros et al., 2018), time (shifts in activity periods; Dubos et al., 2020), and resources (differences in diet; Chesson, 2000; Deso et al., 2026; Schoener, 1974).

Insular species usually occupy narrow distribution ranges and present a low resilience capacity facing perturbations in systems where historical competition and predation were limited (Reaser et al., 2007). In those ecosystems, the loss of anti-predation traits, combined with specialised ecological niches lead to very sensitive communities of invasive exotic species. This can lead to quick reorganisation of communities structure (D’Antonio & Dudley, 1995; MacArthur & Wilson, 1967; Vitousek, 1988), and threatens local extinctions by eradicating endemic species from their natural habitat in favor of the invasive one, as known for some endemic *Phelsuma* species facing *P. grandis* in Mauritius (Buckland et al., 2014). In *Phelsuma* species, long-term coexistence is based on a differentiation of macrohabitats preferences, such as altitudinal gradient or climate type, followed by adaptive radiation (Harmon et al., 2008; Raxworthy et al., 2007; Rocha et al., 2010). Niche partitioning in sympatric context is a key structuring mechanism of diurnal lizard communities and has been convergently observed in phylogenetically independent groups, as described in *Caribbean Anolis* (Leal et al., 1998; Pacala and Roughgarden, 1982), and likewise documented in Mascarene *Phelsumas* (Harmon et al., 2007). At smaller spatial and temporal scales, niche partitioning among sympatric *Phelsuma* consists of specialized perch height within individual trees (Augros et al., 2018; Hagey et al., 2016; Harmon et al., 2007; Noble et al., 2011). In case of strong ecological overlapping between invasive and endemic species, mitigation mechanisms can promote their coexistence, as formerly documented between the introduced species *P. laticauda* and the endemic species *P. robertmertensi* in Mayotte (Augros et al., 2018). In Mauritius, the number of locally coexisting *Phelsuma* species is positively correlated with the vertical diversity of available perching heights, but not with the horizontal diversity; interspecific interactions lead to microhabitat partitioning and to shifts in relative abundances among sympatric species (Harmon et al., 2008). In our system, *P. inexpectata* and *P. laticauda* appear to share same food resources and thermoregulation substrate on endemic screwpine trees *Pandanus utilis* (Deso et al., 2023; Hoarau et al., 2021), creating competition for space. Therefore, perch height represents one dimension of niche partitioning under sympatry. Recent observations indicate strong fluctuation in gecko detection throughout the day, suggesting the possibility of temporal shift in activity (unpublished source), which constitutes a second dimension to be considered. These findings suggest that the competitive advantage of *P. laticauda* (Deso et al., 2023) could drive the decline of *P. inexpectata* and lead to its extinction, as has been observed for *P. lineata* in Madagascar (Dubos et al., 2023a). However, despite slower population dynamics (Deso et al., 2023), *P. inexpectata* has persisted for 11 years, pointing towards mechanisms allowing their coexistence, calling the need to test for niche partitioning between the two species.

Testing for ecological niche partitioning in *Phelsuma* is challenging because of the complexity of their structural habitat, the limited access to the canopy, and potential temporal variation. In this study quantified habitat use dynamics of the endemic *P. inexpectata* and the invasive *P. laticauda* using an optimized drone-based sampling methodology (Dubos et al., 2023b). Prior testing for spatiotemporal responses, we ruled out the possibility that the observed patterns were only related to space or time. We tested for species-specific spatial-only, temporal-only and spatiotemporal patterns of activity. Eventually, we compared our findings with ground-based monitoring to highlight the potential benefit of drone-based monitoring in ecological hypothesis testing. We expect that (i) space-only cannot explain differences in habitat use, hence we predict no difference in perch height between species; (ii) time-only cannot explain differences in activity, therefore we predict no difference in the temporal distribution of detected individuals; (iii) accounting for both space and time enables us to detect potential niche partitioning.

## 2. METHODS

### 2.1 Study species

Both studied models belong to the *Phelsuma* Gray genus, 1825, a group of diurnal geckos native from the Indian Ocean (Austin et al., 2004; Rocha et al., 2010, 2009). They are mainly described as arboreal, living on trunks, branches and leaves from trees and shrubs, they can also locally adopt saxicolous behaviours (Augros et al., 2017; Glaw and Vences, 2007; Probst et al., 2022). *P. inexpectata* Mertens, 1966 or day gecko of Manapany, classified as Critically Endangered (https://www.iucnredlist.org/species/17450049/17450059), is micro-endemic from the southern littoral of Réunion island. Its reproduction is seasonal (september-mars) and its communal egg-laying sites are indentured to *P. utilis* (Choeur et al., 2023; Deso and Probst, 2007). *Phelsuma laticauda* Boettger, 1880, day “gold dust” gecko or “wide tail gecko” (Probst et al., 2022), originate from the north of Madagascar, was introduced in multiple islands throughout the world, including Hawaii, French Polynesia, Florida, Seychelles, the Comoros, Mauritius and Reunion Island since 1975 (Dubos et al., 2023a; Fieldsend et al., 2020; Goldberg and Bursey, 2000; Goldberg and Kraus, 2011; Krysko and Borgia, 2012; Moutou, 1995; Ota and Ineich, 2006). It is commensal to humans, and reproduces all year long with a strong plasticity in egg-laying site selection, which gives it a fast population dynamic (Deso et al., 2023; Goldberg and Kraus, 2011). This species is now spread to the whole island and is classified as an IAS (Dubos et al., 2014; Lund, 2015).

Both species coexist in the south of the island, where they benefit from the same micro-habitats (*P. utilis*, littoral cliffs, anthropogenic environment) and same floral resources (Choeur et al., 2023; Deso & Probst, 2007; Hoarau et al., 2021). The aggressivity and vastest habitat use give *P. laticauda* a strong competitive advantage (Deso et al., 2023; Dubos et al., 2023b). Agonistic interactions (waving tale) induce the withdraw of *P. inexpectata* (Deso et al., 2023; Lund, 2015). The endemic species still maintain itself since the arrival of the invasive, suggesting the existence of an habitat mitigation mechanism between the two (Augros et al., 2018; Cordero et al., 2024), to which patterns need to be quantified.

### 2.2 Study site

Sampling took place in the botanical garden of Le Café Grillé, in the south of La Réunion (21.30° S, 55.42° E), where *P. inexpectata* has been observed in the domain since 2021 and *P. laticauda* since 2015, being now the most abundant one (Deso et al., 2023). The microhabitat is characterised by two patches of vegetation composed of two hedges of 80 *P. utilis* located on the edge of the garden, the length of the first patch is 14m and the second one is 18m, with a maximal height of 12m which are delimitated by rocks that protect them from visitor’s trampling.

### 2.3 Drone-based survey

Surveys were effectuated every hour for 7 hours a day, in total, 21 days of surveys were done from February to May 2026 with the help of a DJI MINI 5 Pro FMC drone of C0 classification. Each patch was horizontally pictured, towards the trunks and vertically, towards the canopy. Angles and shots were diversified in order to maximise the patch’s coverage. One survey included 21 pictures following a defined flight path (Fig. 1), which produced 147 pictures a day. The shot’s distance was about 3m from the tree and 2.5m from the ground for horizontal shots and from 2.5m and 3m from the top of the canopy depending on wind conditions to prevent collisions with the palms of the *P. utilis* but to also maximise detection (Dubos et al., 2023a). In total, 3087 pictures were taken and annotated in the LabelImg software (v.LabelImg/1.8.1) by framing the observed geckos and indicating the corresponding species. Perch height was normalized from 0 to 1 by direct visual estimation, which allowed us to compare the heights in their biological function by accounting the difference in tree heights.

**Fig. 1.**
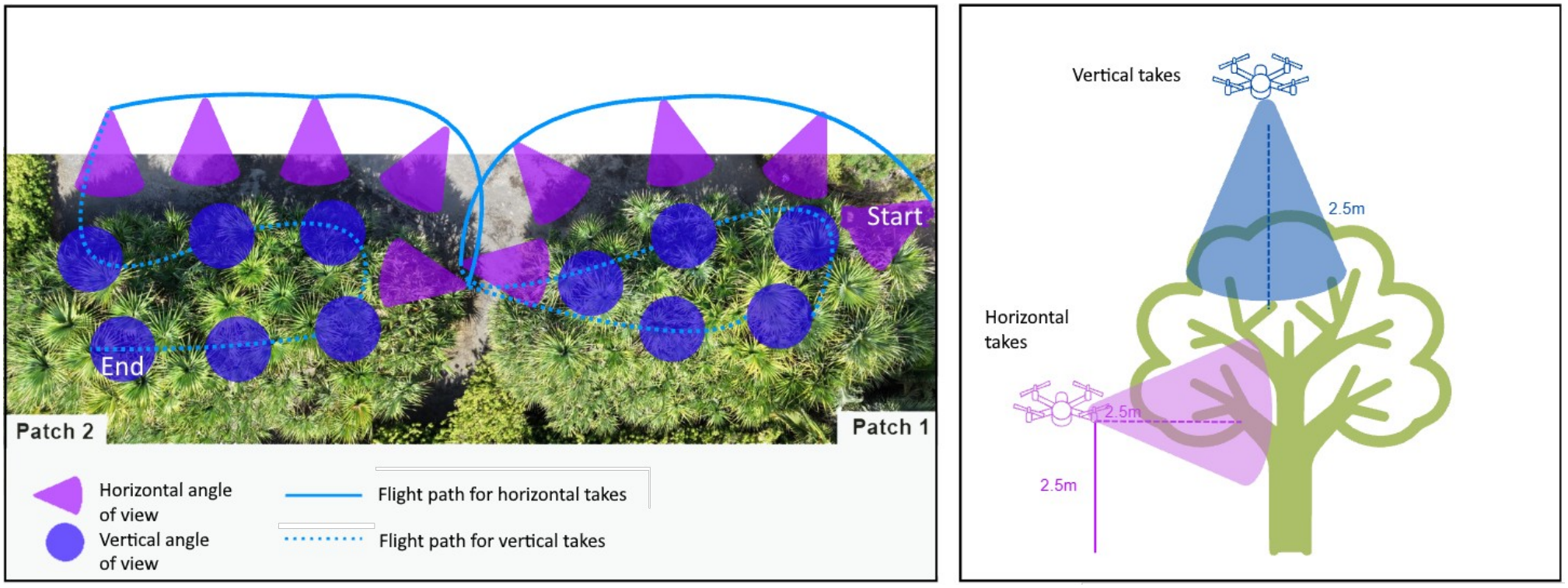
Drone-based survey design, with flight path (blue lines) and angle of view characteristics.

### 2.4 Testing for spatial partitioning

We tested for a difference in median perch of height between the two species using Wilcoxon-Mann-Whitney test. A difference in median perch height might not necessarily represent a spatial partitioning per se (e.g. in case of a large variability in perch height for both species and strong overlap). As a complementary test, we also tested for a difference in perch height distribution frequency between the two species using Kolmogorov-Smirnov test. Finally, we grouped the heights in three qualitative stratas: roots, trunk and canopy, in order to observe if global proportions of detection differed between species. A Chi² test of independence was applied to a contingency table specie x height category, to verify if the distribution of observations in these heights classes differed from the expected one under the independence hypothesis between species and category. If this text appears significant, then both species use height classes in different proportions, according to the hypothesis of a vertical partitioning of the habitat. Finally, a stacked bar chart of the proportions allowed to visually identify which categories are more or less linked depending on the species.

### 2.5 Testing for temporal partitioning

In order to verify that the potential spatiotemporal partitioning of the habitat (nextly called “vertical phenology”) is not only the reflect of very different diurnal activity patterns between species (for example example a strictly morning specie and the other in the afternoon), we examined their activity patterns by based on the number of detected individuals by species depending on time of the day. We compared the distribution of their daily activity, as measured by the frequency distribution of individual detections per hour, using the Kolmogorov-Smirnov test.

### 2.6 Testing for spatiotemporal partitioning

We firstly examined the fluctuations of perch height throughout the day with local regression curves (LOESS), separately adjusted for each species. These smoothed curves provide an estimation of the mean height for each hour, and mainly serve as a descriptive tool to compare vertical trajectory of both species throughout the day. To test if the relation between height and hour differed between species, we adjusted Generalized Additives Mixed Models (GAMMs, with k = 4 degrees of freedom; Wood, 2011) with perch height as the response variable and time of day as a smoothed function (spline effect) to capture a potential non-linear relationship between time and perch height. We ran a first model (GAM1) that included a smoothed function common to both species, whereas a second model (GAM2) allowed for a smoothed function by species (species × time interaction). Each model included the fixed main effect of the species, along with a random effect of date to take into account the non-independence of repeated observations between days (i.e. corresponding to variation in activity between days related to the weather or animal movement). Both models were compared on the basis of the information theory (Burnham & Anderson, 2002) and of the information criterion of Akaike (AIC), residuals of the most suited model were verified ex post, without any notable global residual structure.

To describe more precisely the changes in position in the vertical column, we classified perch heigh indices into three classes (high, mid, low) and tested the hypothesis of a spatiotemporal partitioning in terms of number of observed individuals by strata and time unit. The number of individuals by stratas and by hour (round the hour) was calculated with a contingency table, and brought in terms of proportion by species (% of detected individuals in the canopy, trunk and roots). For each category, LOESS curves were separately adjusted by species in order to represent the fluctuations, throughout the day, of the probability to observe an individual in each strata. These smoothed categorical curves permitted the transfer of presence observation between roots, trunk and canopy for earache species, and to more precisely link vertical phenology profiles to used vegetal structures in order to draw biological conclusions.

### 2.7 Comparison with ground-based survey

We quantified the benefit of drone-based monitoring compared to human-ground-based survey in terms of (1) field cost-effectiveness of gecko counts and (2) observer bias correction in estimated perch height. One trained observer (IM) performed visual counts along a transect that strictly followed the drone flight path, simultaneously to the drone flight sessions (i.e. one transect every hour, 7 times a day, total 15 sampling sessions between February and May 2026). Each individual was noted, along with the species, sex, age, time of day and relative perch height.

We selected only drone images taken from horizontal angles of view only for a fair comparison with ground-based surveys in terms of individuals detected per unit of time spent on the field. This excludes the time spent examining drone images, which underestimates the total time spent to detect individuals, but is relevant in a context of development of automated pattern recognition algorithms trained to count geckos (Aota et al., 2022). We tested for a difference in detection rates using Mann-Whitney-Wilcoxon median paired test. We also tested for a bias related to the species with a χ² test comparing the proportions of *P. inexpectata* and *P. laticauda* for each method.

To highlight a potential bias in perch height estimations, we used all drone images available and compared the median relative perch height for each species and methods using Mann-Whitney-Wilcoxon test. [eventuellement] To highlight the impact of drone-based monitoring on ecological hypothesis testing, we reran our GAMMs described in section 2.6 but only with ground-based data for comparison. All statistical tests effected in this study were realised under R statistical software (R Core Team, 2025).

## 3. RESULTS

### 3.1 Spatial partitioning

Both species used the whole vertical gradient of perches and height categories (relative perch height ranged from 0 to 1 for both species). *P. laticauda* perched slightly higher than *P. inexpectata* (mean relative perch height = 0.70 *versus* 0.64 respectively; median = 0.8 *versus* 0.7; Wilcoxon–Mann–Whitney test, p = 0.041) (Fig. 2). We found no significant difference in perch height distribution (D = 0.11203, p-value = 0.057), suggesting no clear habitat partitioning (Fig. 3): Both species showed two main peaks around 0.1 and ∼0.95, reflecting more noticeable observations on the trunk and in the canopy. *P. laticauda* showed an additional minor peak at the centre of the tree (height index = 0.5). The height categories that the observed proportion of individuals in the roots is approximately double for *P. inexpectata* (∼22%) compared to *P. laticauda* (∼14%), whereas the latter occupies proportionally more the canopy (∼47%) and the trunk. This distribution difference between species is supported by the χ² test (p = 0.025).

**Fig. 2.**
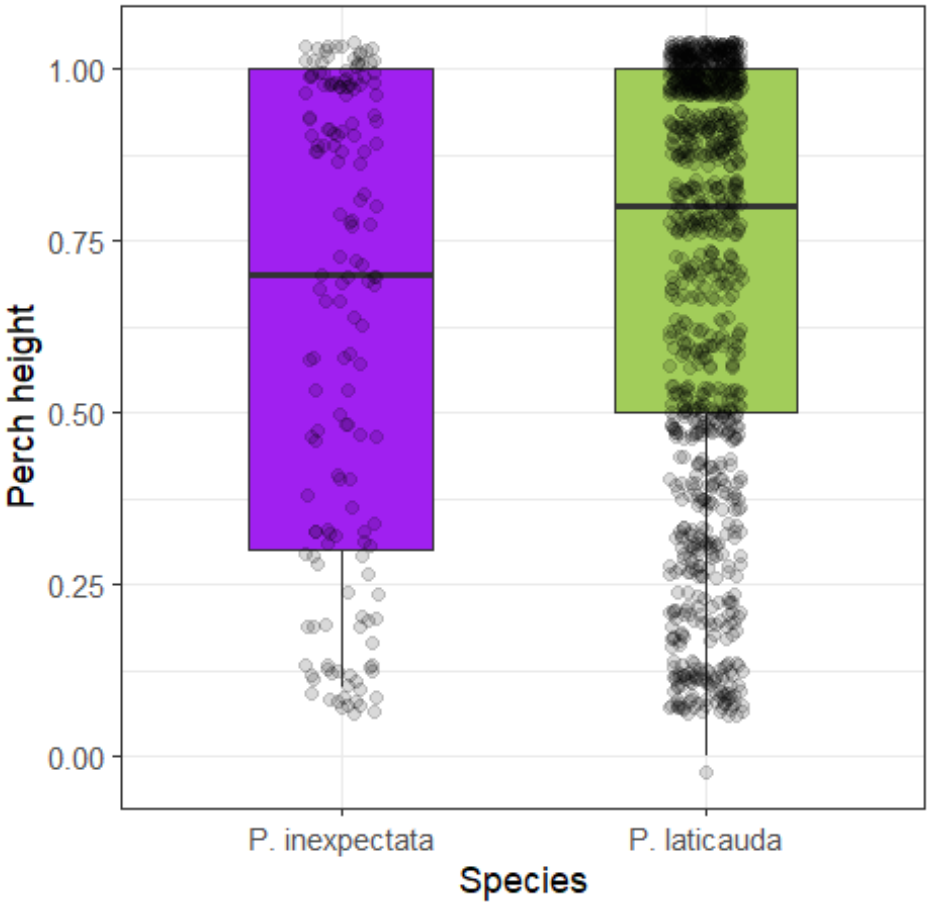
Variation in perch height for two *Phelsuma* species. Perch height was normalized (0 corresponds to the bottom of the tree, 1 corresponds to the top). Boxes are composed of the first decile, the first quartile, the median, the third quartile and the ninth decile. Each point represents one observation of a gecko.

**Fig. 3.**
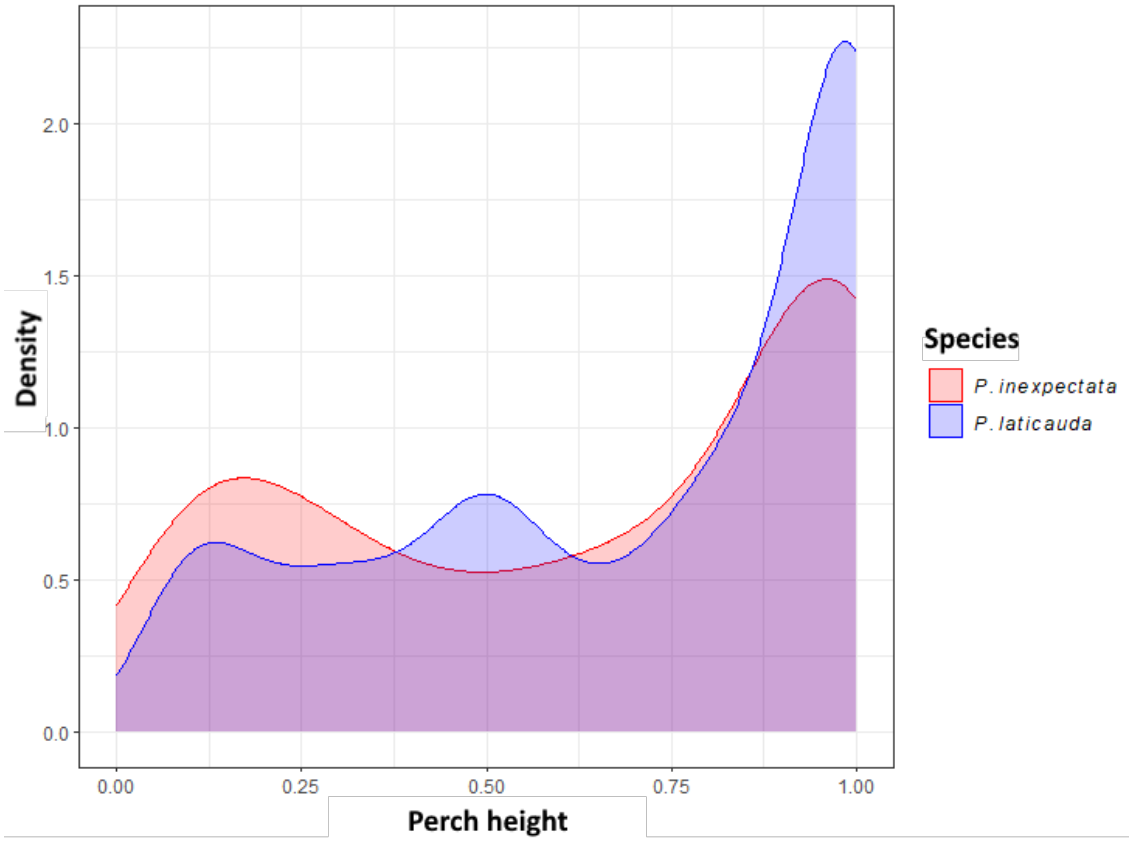
Density distribution of perch height for two *Phelsuma* species. Perch height was normalized (0 corresponds to the bottom of the tree, 1 corresponds to the top).

### 3.2 Temporal partitioning

We found similar early activity patterns for both species, with a maximum activity between 10:00 and 11:00, followed by a decrease of activity between 13:00 and 14:00 and a resurgence between 15:00 and 17:00 (Fig. 4). We found no difference in daily activity patterns between species (D = 0.110, p = 0.062), supporting the hypothesis of an absence of temporal-only partitioning.

**Fig. 4.**
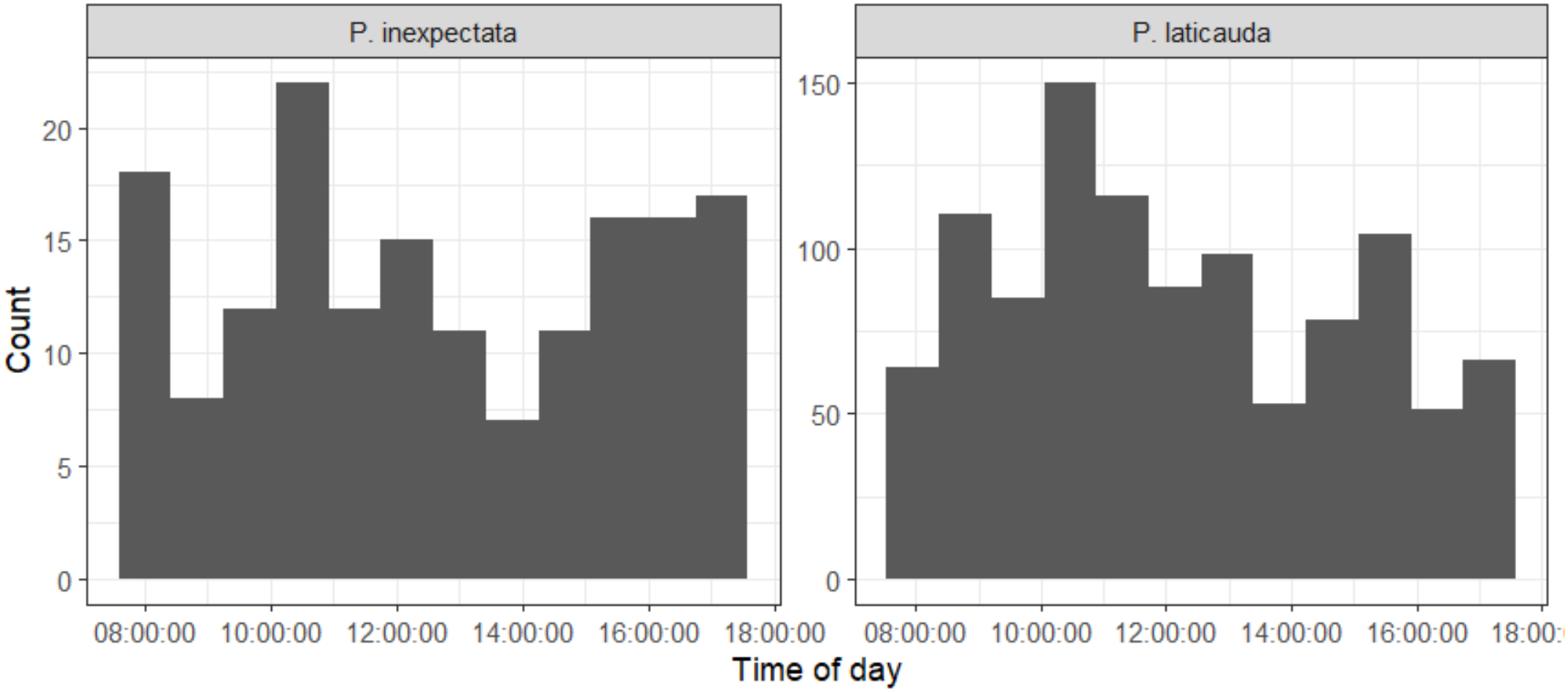
Frequency distribution of gecko counts throughout the day for two *Phelsuma* species.

### 3.3 Spatiotemporal partitioning - Vertical phenology

Perching height varied non-linearly throughout the day for *P. laticauda* and an almost-linearly one for *P. inexpectata*, with visually distinctive trajectories (Fig. 5, S1). Mean perching height of *P. inexpectata* increased from ∼0.57 to 0.7 through the day, while *P. laticauda* climbs up the tree from ∼0.54 to 0.72 from 8:00 to 12:00, then perch height slightly decreases to intermediate levels until ∼14:00 before picking again at ∼0.87 around 17:00. We observed a slight increase in perch height for *P. inexpectata* highly synchronized with a decrease for *P. laticauda* around 14:00 (Fig. 5). This was confirmed by the Generalized Additive Models: the model including only a smoothed function of the hour common to the two species (AIC_GAM1_ = 585.5) was less parsimonious than the one allowing a smoothed function per species (i.e. interaction Species ✕ spline(Time); AIC_GAM2_ = 588.6; ΔAIC = 3.1). Vertical phenology differs between *P. inexpecata* and *P. laticauda*, which supports the hypothesis of a spatiotemporal partitioning of their structural habitat.

**Fig. 5.**
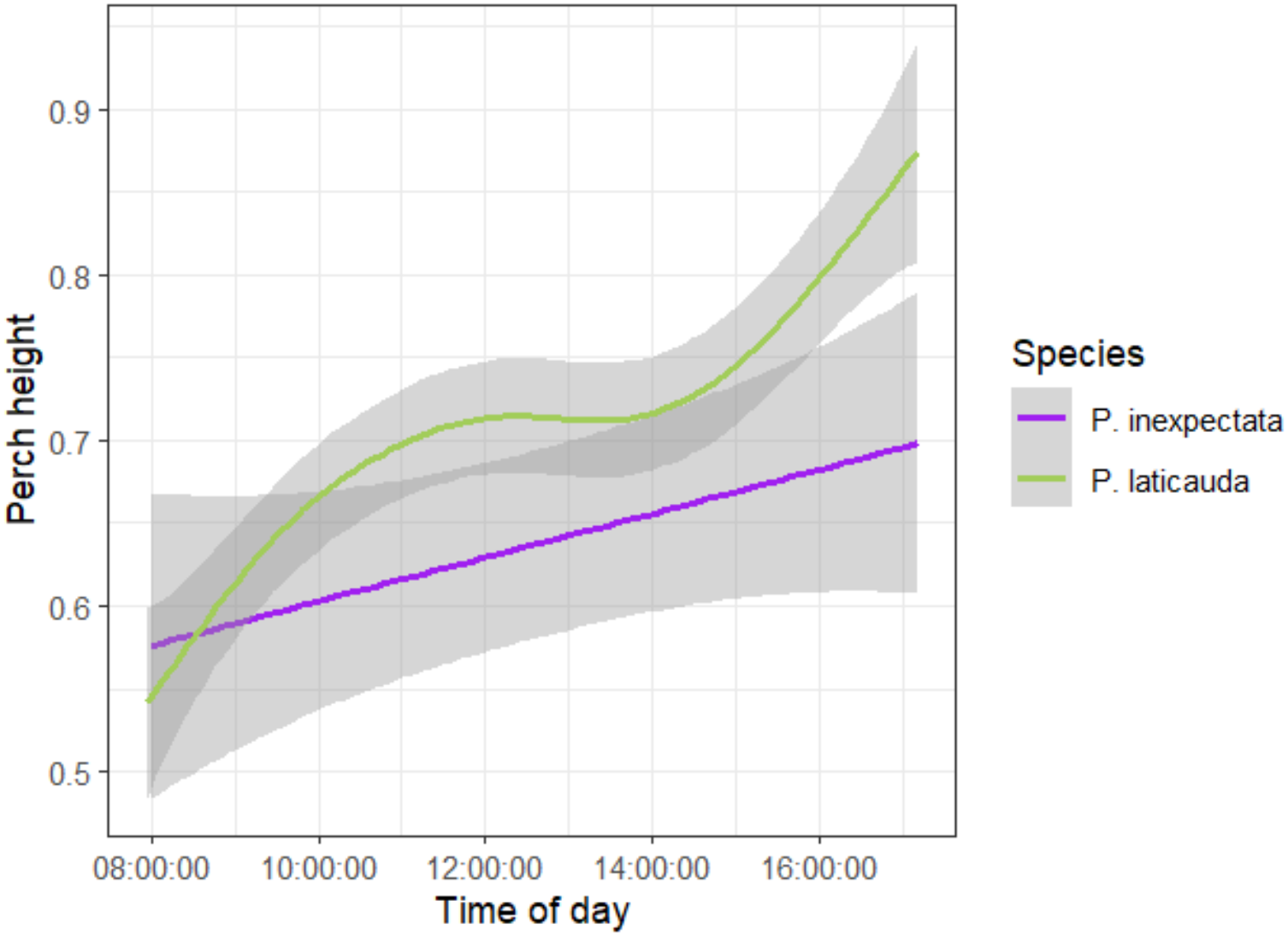
Predicted values of perch height for two Phelsuma species throughout the day, estimated from GAMMs.

**Fig. 6.**
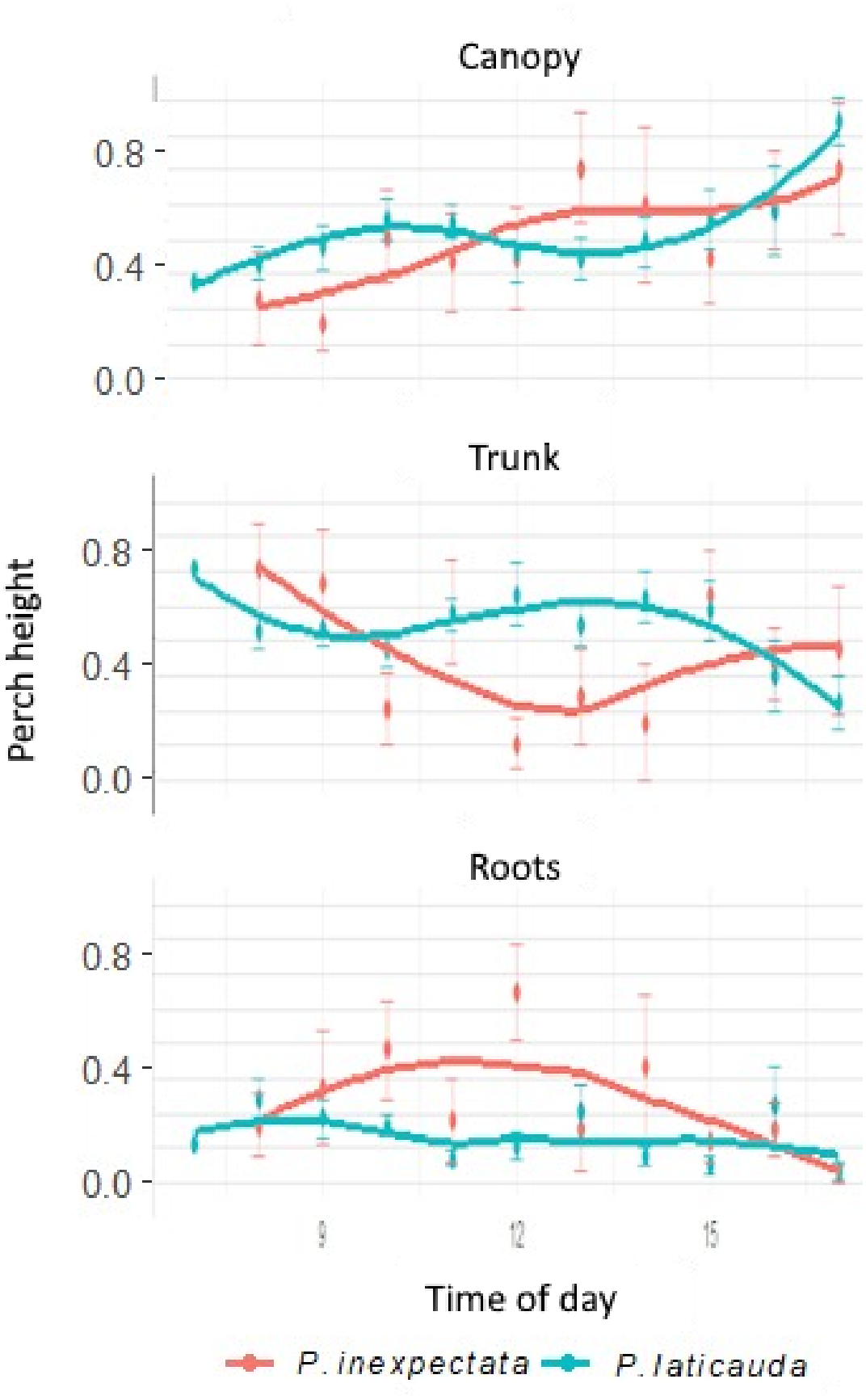
Height-class specific variation in perch height for two *Phelsuma* species. Curves represent LOESS regressions. Error bars represent the standard error.

The classification into three height classes showed that the probability to occupy the canopy is higher for *P. laticauda* between 8:00 and 12:30, and after 15:30 (Fig. 7). The probability to occupy the trunk is almost always superior for *P. laticauda* throughout the day. Conversely, *P. inexpectata* presented a higher probability to be spotted in the roots during the majority of the day. The switch in probability of detection between the two species mainly occurs between the trunk and the canopy: it is precisely when the probability to be in the canopy is highest for *P. inexpectata* that its probability to occupy the trunk decreases (around 12:30-13:00), before a decrease in probability of canopy occupation and that the trunk occupation re-increases until it’s stabilized to even levels for those two strata.

**Fig. 7.**
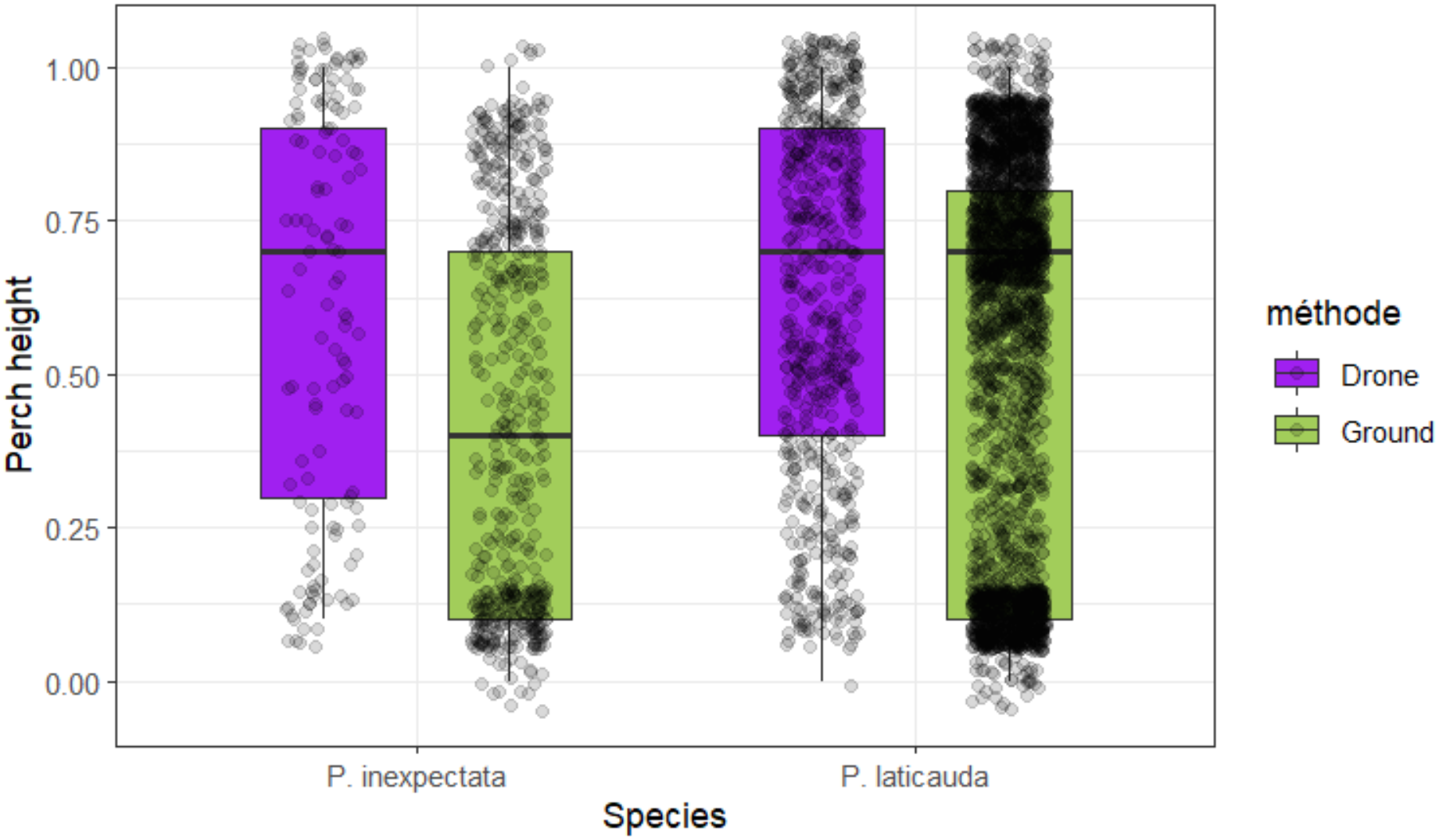
Variation in perch height for two Phelsuma species estimated from two field sampling methods (i.e. drone-based monitoring and ground-based monitoring).

### 3.4 Drone vs ground

Although more individuals were detected with visual counts (n = 3402 *versus* 791 with drones), we found better cost-effectiveness with drone-based surveys. Accounting for the time of observation in the field, detection rates were three times higher based on drones for both species (3.2 individuals per minute for drones versus 1.0 for visual counts; *P. inexpectata*: W = 5315, p = 6,1×10−14 ; *P. laticauda*: W = 11812, p = 3,5×10−15). Perch height was highly underestimated with ground-based monitoring. On average, perch height of *P. inexpectata* dropped from 0.61 with drones to 0.43 with the ground surveys (Δ = 0.18; W=47899, p=2,606×10−9), while that of *P. laticauda* decreased from 0.63 to 0.55 (Δ = 0.08; W=1011859, p=1,025×10−9; see medians in Fig. 7). Patterns of habitat use dynamics were highly different between drone- and ground-based monitoring, with a continued decrease in perch height for *P. laticauda* and a bimodal variation for *P. inexpectata* (Fig. S2).

## 4. DISCUSSION

We used drone imagery to quantify habitat use dynamics of two coexisting species, *Phelsuma laticauda* and *Phelsuma inexpectata*, and found support for spatiotemporal niche partitioning. Prior to validating this hypothesis, we ruled out the possibility of a purely spatial, or purely temporal niche partitioning, highlighting the need to consider both dimensions at high resolutions. We further show that drone-based monitoring prevents massive sample bias for ecological niche studies.

### 4.1 Habitat use dynamics in *Phelsuma*

Our study species used the whole vertical gradient of screwpine trees *Pandanus utilis* throughout the day. This is likely related to multiple functions fulfilled by the tree such as thermoregulation (mostly for the canopy and sunspots on trunks and branches), retreat (inside the foliage and the root system), feeding (mainly at the bottom of the canopy where fruits can be found, as well as invertebrate larvae available in the water collected between leaves; Hagey et al., 2016), and reproduction (egg laying between leaves and inside tree holes). Our data does not allow determining whether individuals use the entirety of the vertical gradient. While it is possible that some individuals move from the bottom of the tree to the top, we suspect that the most competitive individuals select the most optimal microhabitats, as already shown in other arboreal reptiles (Bush et al., 2016; Goerge and Miles, 2024), which may be expressed by perch height. This is presumably the case for *P.inexpectata*, with whom juveniles tend to be observed more often at the level of the roots, while large individuals tend to be observed between the trunk and the top, as in other arboreal reptiles (Barnett and Poe, 2023; Razafimahatratra et al., 2008). We found higher perch for *P. laticauda* on average, which is consistent with Augros et al. (2018), and may be explained by the higher territoriality of the species compared to *P. inexpectata* (Deso et al., 2023). We also found that both species are less detected during the hottest hours of the day (around 2pm). This is most likely related to thermoregulation, which suggests that both species are close to the upper limit of their thermal tolerance under these conditions (Tewksbury et al., 2008). Projections of future climate suitability indicate an extreme climate risk for *P. inexpectata* (Dubos et al., 2022) but not for *P. laticauda* (Dubos et al., 2023b). Therefore we expect that detection rates may decrease during the hottest hours of the day with climate warming for *P. inexpectata* as a result of behavioural response to changing conditions (Kearney et al., 2009), which emphasizes the need for more intensive and cost-effective monitoring.

### 4.2 Spatiotemporal niche partitioning

This study represents one of the first to find evidence for spatiotemporal niche partitioning between an invasive species and a native one (Blubaugh et al., 2022; Louhichi et al., 2024). Ecological niche partitioning through space only, or time only is frequently found after the establishment of an invasive species in a new ecosystem (Albrecht & Gotelli, 2001; Cordero et al., 2024; Cornuault et al., 2015; García-Rodríguez et al., 2023; Montaña et al., 2025; Wang et al., 2021; Zou 2025). While some studies may conclude that invasive species drive purely spatial partitioning, sampling at low temporal resolution may only represent a state at a given moment, and omit potential dynamics in habitat use. With a 1-hour resolution, we could highlight an alternation in the main perch height class, a pattern that would have been omitted with a single daily session. On the other hand, studies of purely temporal partitioning in animals are actually the result of a lack of detection of a species during sampling (e.g. most individuals of a given species are hidden in their retreat sites while those of the other species are active and detectable). Hence, they also represent a spatiotemporal partitioning but with a lack of information on the whereabouts of undetected individuals. Here we show that some individuals can be active despite being undetected with classic ground-based observation protocols when their activity occurs in an inaccessible location. Considering both space and time at high resolutions contributes to a better understanding of species habitat use and interspecific interactions, as well as the impact of invasive species on native ones.

Data from drone imagery showed us that a significant proportion of geckos are active in the canopy. Hence, the observed differences in vertical phenology cannot be explained by a simple lap in activity hours as previously found in rodents (Cordero at al., 2024).

Niche partitioning is presumably driven by thermoregulation needs and the territoriality of *P. laticauda*. Behavioral observations of *P. laticauda* categorized it as the most aggressive (Deso et al., 2023; Lund, 2015), which is expressed in our system by a marked asymmetry in favor of the invasive species over the threatened endemic one. Temperatures are the lowest at dawn, and reptiles tend to bask at first lights (e.g., Díaz, 1997). The more aggressive *P. laticauda* may actively exclude *P. inexpectata* from sun-exposed substrates (i.e. the tree canopy and sun spots on vertical trunks). It appears that *P. inexpcetata* can access optimal thermoregulation sites only later in the day, probably once *P. laticauda* has reached sufficiently high body temperatures.

The spatiotemporal partitioning was well supported by our analyses but with significant overlap. In other words, there is no absolute withdrawal of all individuals of one species by the other at a given space or time. This pattern is commonly found in studies of niche partitioning (Albrecht & Gotelli, 2001; Cordero et al., 2024; Dubos et al., 2025; García-Rodríguez et al., 2023; Wang et al., 2021). It is also consistent with the fact that *P. inexpectata* and *P. laticauda* share very similar ecological requirements (Hoarau et al., 2021; Porcel et al., 2021). Moreover, both species can be present on a single sunspot or on fruits without any agonistic behaviour most of the time, and large individuals from one species may trigger the escape of smaller individuals from its competing species (Deso et al., 2023). The overlap presumably resulted from fine-scale variation in territorial interspecific interactions along the height gradient.

Niche partitioning may explain why *P. inexpectata* persists after more than 10 years of sympatry with the more competitive *P. laticauda*, as it represents a mechanism of mitigation (Cordero et al., 2024; Zou 2025). The present scheme is consistent with the work showing that the local existence of multiple *Phelsuma* spp. relies on a vertical differentiation of perching heights and micro-supports (Augros et al., 2018; Harmon et al., 2007). Coexistence between native *Phelsuma* spp. exists in the Comoros, Mauritius and the Seychelles, where species perch at various heights as a result of trophic specialization (Harmon et al. 2007; Noble et al., 2011; Hagey et al., 2016; Augros et al., 2018). It is possible that such partitioning allows long term coexistence between the native *P. inexpectata* and *P. laticauda*, as formerly hypothesized (Porcel et al., 2021). However, *P. laticauda* has already driven the decline of other species (e.g. *P. lineata* in Madagascar; Dubos et al., 2023b). Moreover, *P. laticauda* may have forced *P. inexpectata* into suboptimal conditions, therefore questioning the viability of endemic populations. Out of precaution, the monitoring of both populations should be continued, and should be extended to other systems (e.g. in the range of *P. serraticauda* in Madagascar; Dubos et al., 2014). It could furthermore be interesting to monitor the population rates, with demographic studies testing whether recruitment, mortality and migration rates remain stable for *P. inexpectata* despite the relegation. Finally, future studies may include individual surveys in order to characterize more precisely individual daily movement for a better understanding of habitat use.

### 4.3 Monitoring with drones

We demonstrated that drone-based monitoring prevents the omission of many individuals, therefore correcting for a strong bias in estimations of activity and abundance, as well as studies of habitat use and its dynamics. Drone enabled us to better estimate (1) perch height, (2) activity in inaccessible structures (e.g., unexpected high activity in the canopy at noon) (3) dynamics of microhabitat use and differences between species. Drone-based monitoring can be applied in many contexts such as surveillance and early detection of IAS (Aota et al., 2022), monitoring threatened cryptic species (e.g., reptiles in the canopy and cliffs, marine megafauna; (Landeo-Yauri et al., 2020; Monks et al., 2022), monitoring of protected areas (Bollard et al., 2022). This study shows that drone-based monitoring can also be useful for ecological hypothesis testing. Provided automated tools of individual counting are operational (e.g., Neural network-based pattern recognition), drone enable to get high spatial and temporal resolution in a cost-effective fashion.

### 4.4 Conclusions

Drone-based monitoring helps overcoming biases in animal detection in inaccessible habitats, and increases the possibilities of hypothesis testing for habitat use, phenology and ecological niche partitioning. In addition to increasing cost-effectiveness of surveys and detection of invasive species, this study contributes to address a lack of knowledge upon the complexity of habitat use and responses of native species to biological invasion. Drone-based monitoring provides knowledge that will allow to refine managing actions in zones of coexistence, by targeting more precisely the periods where operations of regulation of IAS will be the most effective. We encourage the development of drone-based moniroting strategies for both IAS and threatened species for a better management of biological invasions and endemic biodiversity.

## Acknowledgements

We are deeply thankful to the *Office Français de la Biodiversité* and *France Nation Verte* for funding this study. We thank Jean-Michel and William Luspot, and all the staff from Domaine du café grillé for their help and support, as well as their contribution to biodiversity conservation. We thank Romain Pinel for wise advices and continued support for drone methodologies.

## Author contribution

ND, GD and LC designed the study. LC and IM collected the data. LC designed the field sampling methods. ND designed the analyses. LC performed the analyses and wrote the first draft of the manuscript. All authors contributed to editing the manuscript and data interpretation.

## Supporting information

**Fig. S1.**
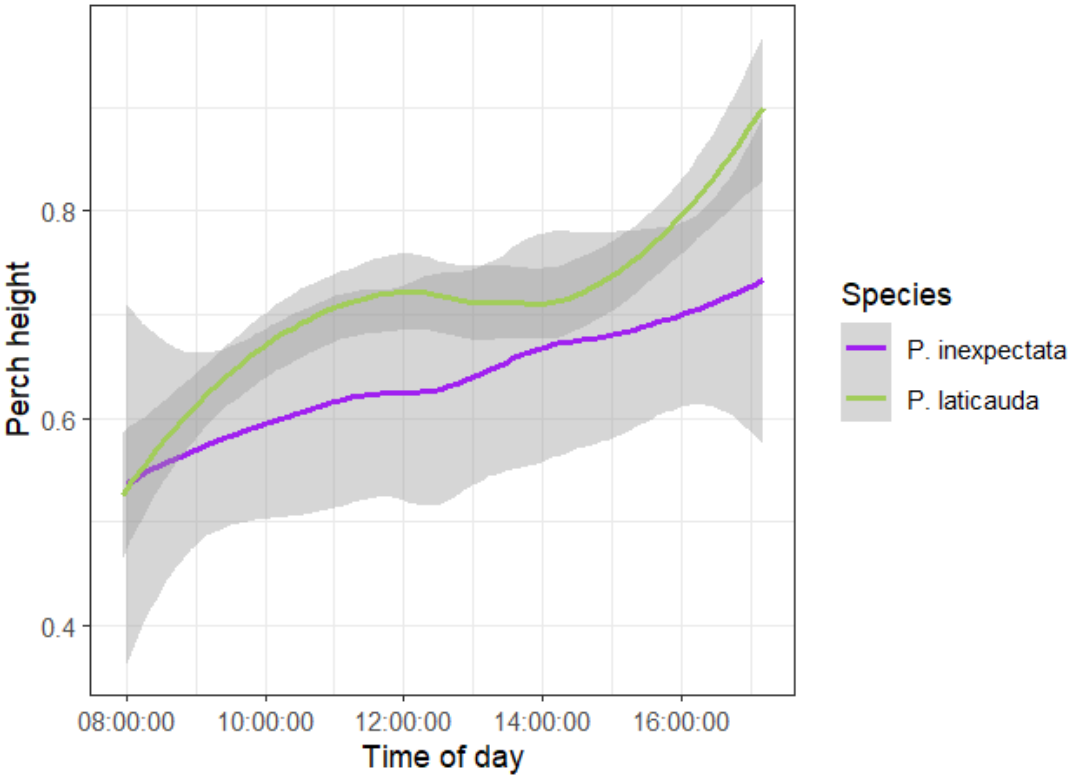
LOESS regression curves of species-specific variation in perch height throughout the day.

**Fig. S2.**
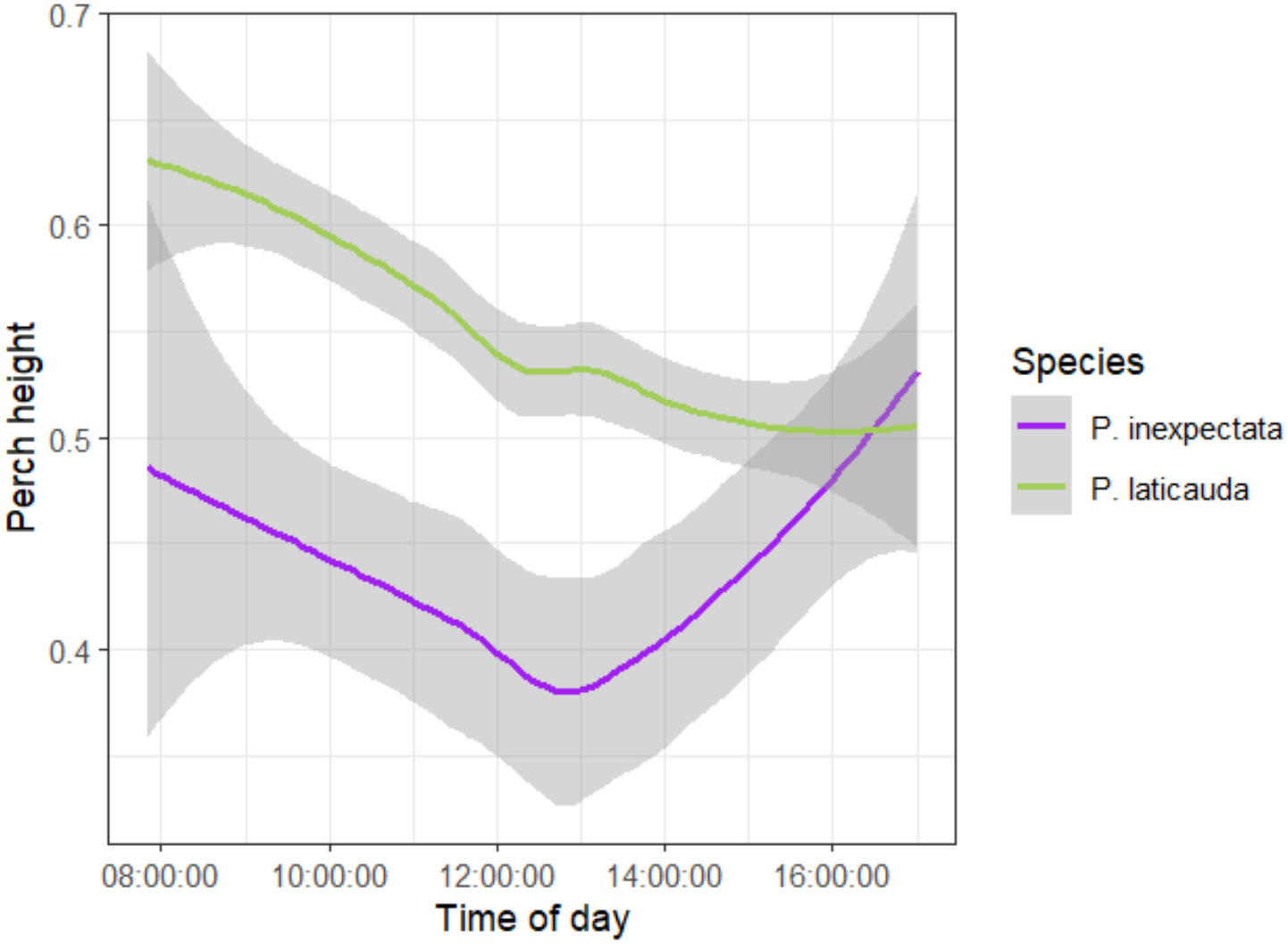
Variation in species-specific perch height throughout the day for two *Phelsuma* species using ground-based monitoring.

